# Identification of liver tumor margins by mechano-optical signatures using pencil-sized Brillouin light scattering probes

**DOI:** 10.64898/2026.12.27.777011

**Authors:** Jennifer Illibauer, Karoline M. Schwendt, Pierre Bouvet, Atieh S. Moghaddam, Paata Pruidze, Wolfgang J. Weninger, Kareem Elsayad

## Abstract

Realizing optimal tumor margins during liver resections is critical for patient survival. Current surgery is typically guided by ultrasound, with margins quantified postoperatively by histological analysis, and higher resolution intraoperative tumor identification is of much interest. We present a Brillouin light scattering (BLS) pencil-sized probe for identifying tumors from surrounding tissue with a high specificity and sensitivity, based on their mechano-optical properties. We find tumors are associated with a decrease in the BLS frequency shift and increase in the BLS intensity, which we attribute to increased weakly-bound water content and decreased absorption, based on Raman spectroscopy and optical absorption measurements. Immediate millimeter-scale tumor-adjacent pathological tissue is found to also exhibit distinct mechano-optical properties, highlighting the potential for identifying narrow margins. We further identify a sensitivity to fatty, cirrhotic, fibrotic tissue and cysts, which exhibit unique mechano-optical signatures. Due to the high spatial resolution (chosen to be 500μm in current design, but tunable to near optical diffraction limit), such probes can prove useful for interoperative guidance, by giving the surgeon or robot perturbation-free high-resolution “mechanical vision”.

---

The liver has a unique ability to regrow itself. As such, up to ∼50% of stage 1 and 2 liver cancers are treated by surgical resection^1–3^. Achieving optimum tumor margins is a critical factor in determining patient recovery and survival^4,5^. On the one hand, it is important to remove all tumorous tissue to prevent recurrence. On the other, it is also important not to remove too much tissue, so that the organ can still function, regrow and recover. Means of checking with high spatial resolution during surgery, whether an adequate margin has been removed, is thus of much interest^6^. This becomes especially important, when excising close to delicate structures (e.g. blood vessels), where margins need to be kept small to avoid inadvertently damaging these. Typical tumor margins range from 1mm–2cm, depending on the location of the tumor, and quantified postoperatively^4^.

Intraoperative surgical guidance for liver tumor resections has over the past decades evolved from being purely “anatomical”-based, to high precision laparoscopic and robotic image guided^7^. The current state-of-the-art combines contrast enhanced Intraoperative Ultrasound (IOUS)^8,9^ and real-time Indocyanine Green (ICG) fluorescence imaging^10^, with 3D Augmented Reality systems^11^ and robotics^7^. Due also to the heterogeneity of different tumors, the efficacy of resections can be expected to increase by combining different complementary modalities that are sensitive to distinct tumor properties. It has long been known that tumors have different mechanical properties from non-tumorous tissue^12^. This has only more recently been explored for perioperative assessment and potential surgical guidance, with techniques such as e.g. Shear-Wave Elastography (SWE)^13–15^.

Here we present the potential of using Brillouin Light Scattering (BLS) spectroscopy via an easy to operate and robotically integrable fiber coupled probe. We show that it provides a distinct and complimentary *mechano-optical* contrast that can, on account of its high spatial resolution, be used for improving tumor margins.

BLS spectroscopy is a non-invasive optical label-free technique that can be used to determine the high-frequency elastic and viscous properties of a material. It does so by spectrally analyzing the inelastically scattered light from GHz acoustic phonons (inherent thermal vibrations in the case of spontaneous BLS)^16^. The extracted parameters in spontaneous BLS experiments typically consist of the BLS frequency shift (*ν_B_*), BLS linewidth (Γ*_B_*) and (less frequently) the BLS peak intensity (*I_B_*). The longitudinal viscoelastic storage and loss modulus (*M*′ and *M*′′) can be calculated with knowledge of the refractive index (*n*) and mass density (*ρ*) in the measurement volume^16^ (Supplementary Text S1). *n* and *ρ* are usually not trivial to obtain in complex heterogeneous biological samples. As such BLS results are often presented as changes in *ν_B_*, Γ*_B_* and *I_B_*, noting that these represent *mechano-optical* contrasts with 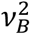 and Γ*_B_ν_B_* mirroring changes in *M*′ and *M*′′, if relative changes in *n*^2^/*ρ* are small in comparison to those of *ν_B_*and Γ*_B_*^17^ (Supplementary Text S1).

The mechanical properties that BLS is sensitive to, generally differ in soft tissue and biofluids from those obtained using techniques that measure mechanics at lower frequencies and with different boundary conditions (such as SWE, Atomic Force Microscopy or Shear rheology),^16–24^ and thus provide an *orthogonal* read-out that may improve resection margins. Technological improvements in BLS spectrometer design over the last decade,^17,25^ have allowed for measurements of sensitive biological samples under physiological conditions. This has led to numerous *ex vivo* studies showing that diverse pathologies are associated with significant changes of the BLS-measured mechano-optical properties in tissues, cells and biofluids,^24,26–33^ including tumors.^28,32–37^

Currently BLS spectroscopy is almost exclusively performed using a bulky microscope frame (or the equivalent) that would be unsuitable for *in vivo* real-time measurements during surgery. There has been some limited recent work on the development of non-microscopy BLS probes^38^ as well as endoscopes for different potential applications.^39–42^ These have focused on either having a coarser or finer resolution than relevant for resection surgery, with distinct design criteria suited for their intended applications. Here we present and benchmark a pencil-sized-probe, with a measurement volume optimized for resection surgery, that a surgeon might practically use during operations, and with a design-operational concept that can also be integrated into robotic surgery.

## RESULTS

We studied livers from 20 body donors < 24 hrs after time of death, 10 of which contained visually identifiable tumors. Measurements were performed at discrete points by placing the BLS pencil-probe in contact with the tissue at the region of interest (Online Methods). A schematic and picture of the BLS pencil-probe, which is fiber coupled to both the laser and BLS spectrometer is shown in Figure 1A. The probing light (532nm wavelength) is delivered to the sample via a central multimode fiber and collected via a hexagonally arranged *ring* of fibers, yielding an effective sampling spot of ≈ 500 μm in diameter at the tip of the probe. The spectra is analyzed using a 6-pass Tandem Fabry Perot interferometer (Online Methods).

**Figure 1:**
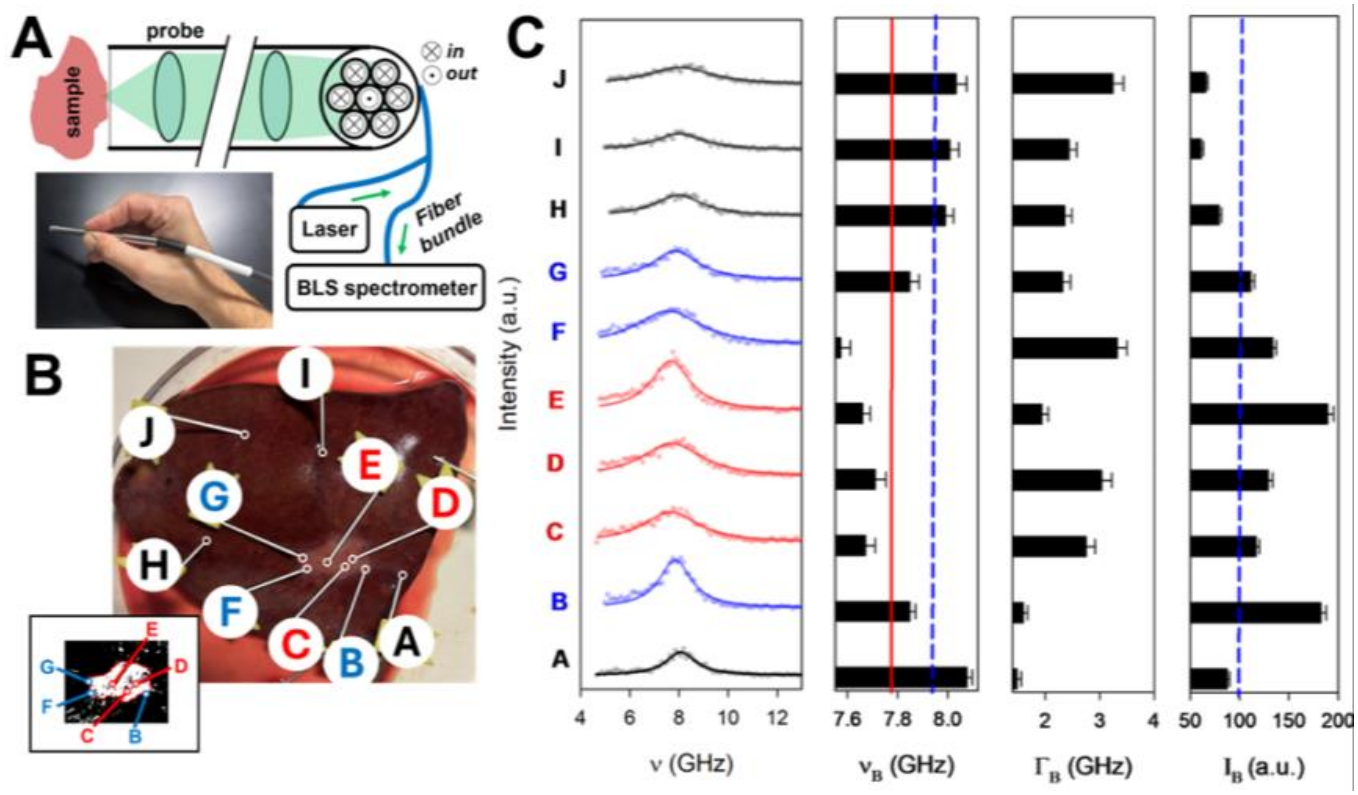
Probe & Example Spectra. **A:** Pencil-BLS probe. **B:** Liver with tumor (white region in inset). C, D & E are inside tumor; B, F & G at tumor margin; A, H, I & J >1cm from tumor. **C:** BLS spectra at each positions: inside (*red*), periphery (*blue*) and >1cm from tumor (*black*). Also shown are BLS shift *ν_B_*, linewidth Γ*_B_* & intensity *I_B_*. *Red* & *blue* lines show cut-offs that may be used to delineate margins. (Error bars = standard errors of mean).

Example spectra collected using the probe for a pathological sample at, near and away from a primary tumor are shown in Figure 1B & 1C. Regions within the tumor (positions C, D and E) and in the immediate vicinity (positions B, F and G) show a notable decrease in *ν_B_* and increase in I*_B_*. This is more apparent when performing incremental measurements across a surface tumor, an example of which is shown in Figure 2 for two perpendicular measurement lines (X and Y, drawn in Figure 2A) in 2mm steps.

**Figure 2:**
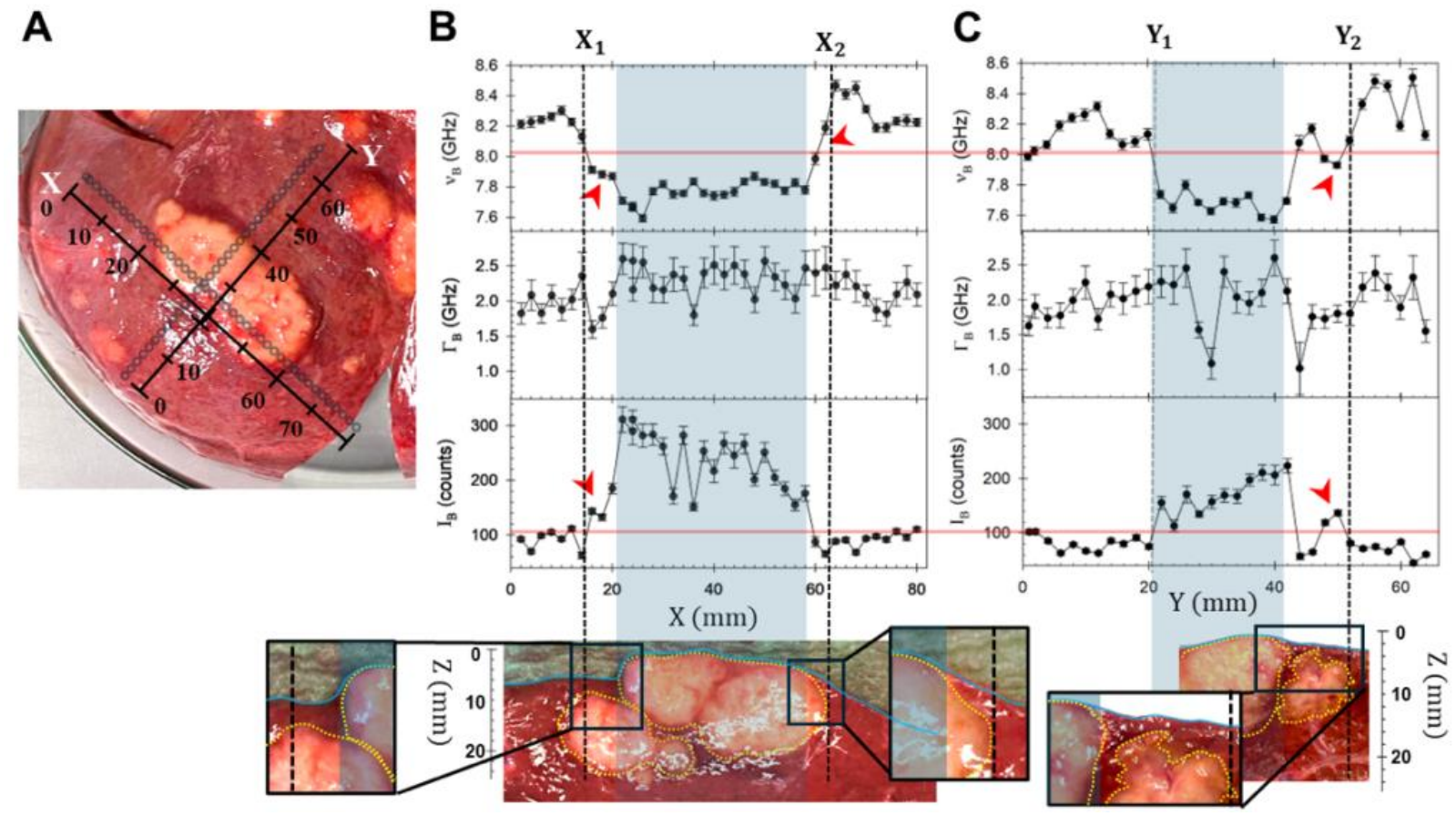
BLS probe measurements across tumor. **A:** Photograph showing positions of measurements at and around tumor. **B & C:** Measured *ν_B_*, Γ*_B_* and *I_B_* along directions “X” and “Y” shown in A. Shaded blue region shows visual extent of tumor. Dashed horizontal lines (X_1_, X_2_, Y_1_and Y_2_) indicate “safer” tumor margins based linear regression analysis (see main text). Red arrows indicate tumor-consistent spectral features outside of tumor periphery. Error bars = standard error of mean for each of the fitted parameters.

Analysis of all 20 livers from different donors reveal an expected variability (Figure 3A-3E), yet statistically significant differences in both *ν_B_* and I*_B_* between tumors (labelled *PT*) and regions >1cm away from tumors (labelled *P*), as well as livers with no signs of tumors (labelled *H*). Interestingly *ν_B_* also showed significant differences between liver tissue that had no visible tumors and liver tissue with tumors >1cm away from tumors (*P* and *H*), potentially suggestive of a macroscopic (tissue wide) pathological response. Based on the observed trends we find a more significant difference is apparent in the constructed parameter *B* = *ν_B_*/(Γ*_B_I_B_*), plotted in Figure 3F, which may be useful as a delineator for tumorous tissue. We note that Γ*_B_I_B_* is proportional to the integrated area under the BLS peak and thus also presents a more robust parameter (in the presence of significant instrumental broadening and multiple scattering).

**Figure 3:**
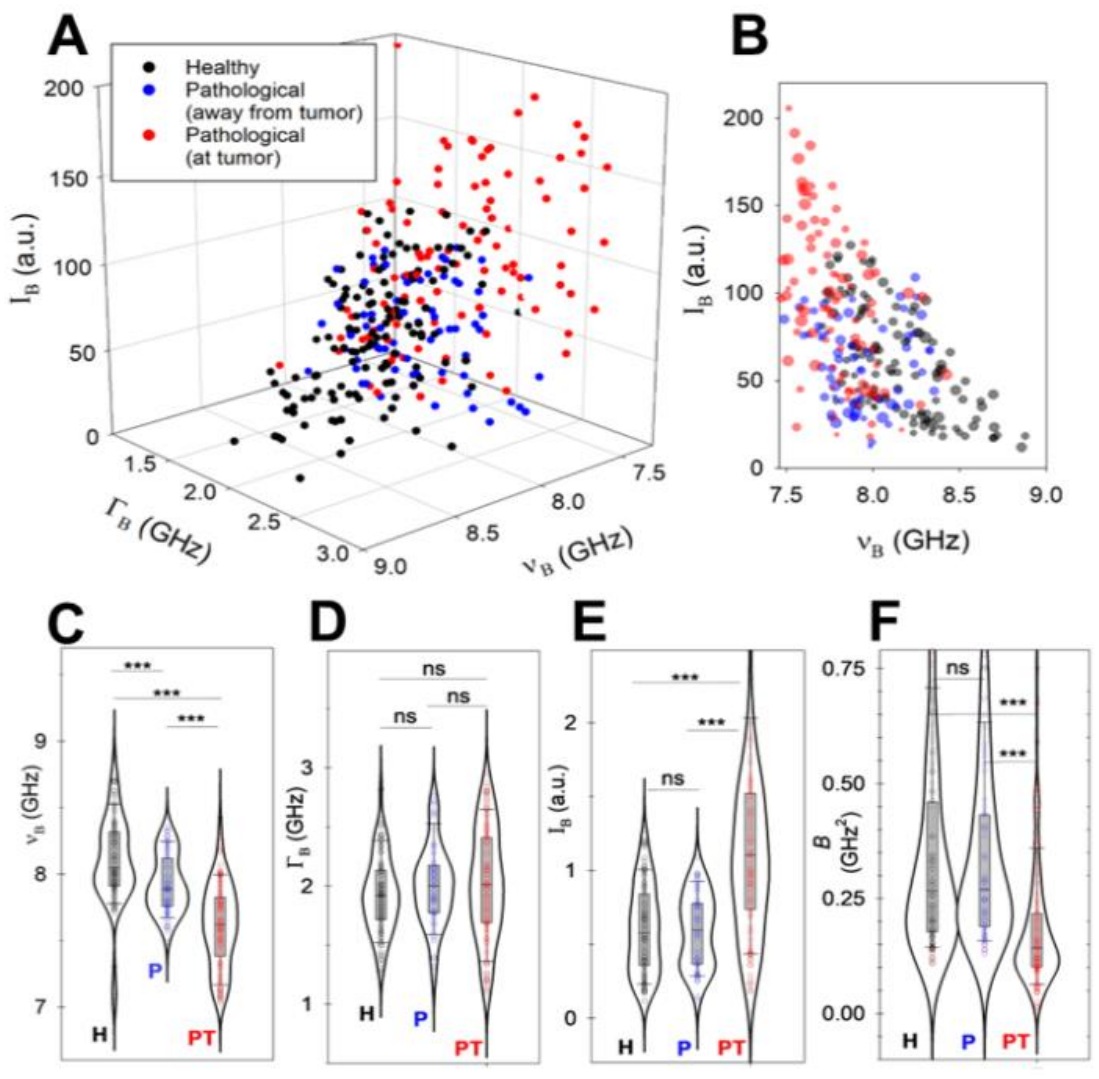
BLS frequency shift *ν_B_*, linewidth Γ*_B_*, and intensity I*_B_* in tumorous and non-tumorous liver. **A:** Plot of the three parameters for healthy (*black*), pathological >1cm from tumors (*blue*) and pathological at site of tumors (*red*). **B:** *ν_B_*-*I_B_* projection of A (bubble sizes are proportional to Γ*_B_*). Non-tumorous and tumorous tissue have Spearman Correlation coefficients between *ν_B_* & *I_B_* of *ρ* = −0.6 and *ρ* = −0.5, respectively (Supplementary Text S4). **C-E:** Violin and box plots (showing median and interquartile ranges) of *ν_B_* (**C**), Γ*_B_* (**D**), and *I_B_* (**E**). H = liver tissue with no visible pathology (“Healthy”); P = non-pathological tissue in tissue with tumor (>1cm from tumor(s)); PT = tumor. *** = p<0.001; n.s. = Statistically no significant difference based on Mann-Whitney Rank Sum Test. *n_H_* = 132; *n_P_* = 65; *n_PT_* = 133. Box plots show 75^th^ percentiles (with line marking the median), whiskers show the 90^th^ and 10^th^ percentiles.

Histological cross-sections reveal the presence of pathological (tumor-adjacent) tissue in the mm-scale periphery of tumors (that is visually indiscernible from non-tumorous tissue by unaided optical inspection), still shows anomalies in the measured BLS parameters, with respect to regions further from the tumor (Figure 4).

**Figure 4:**
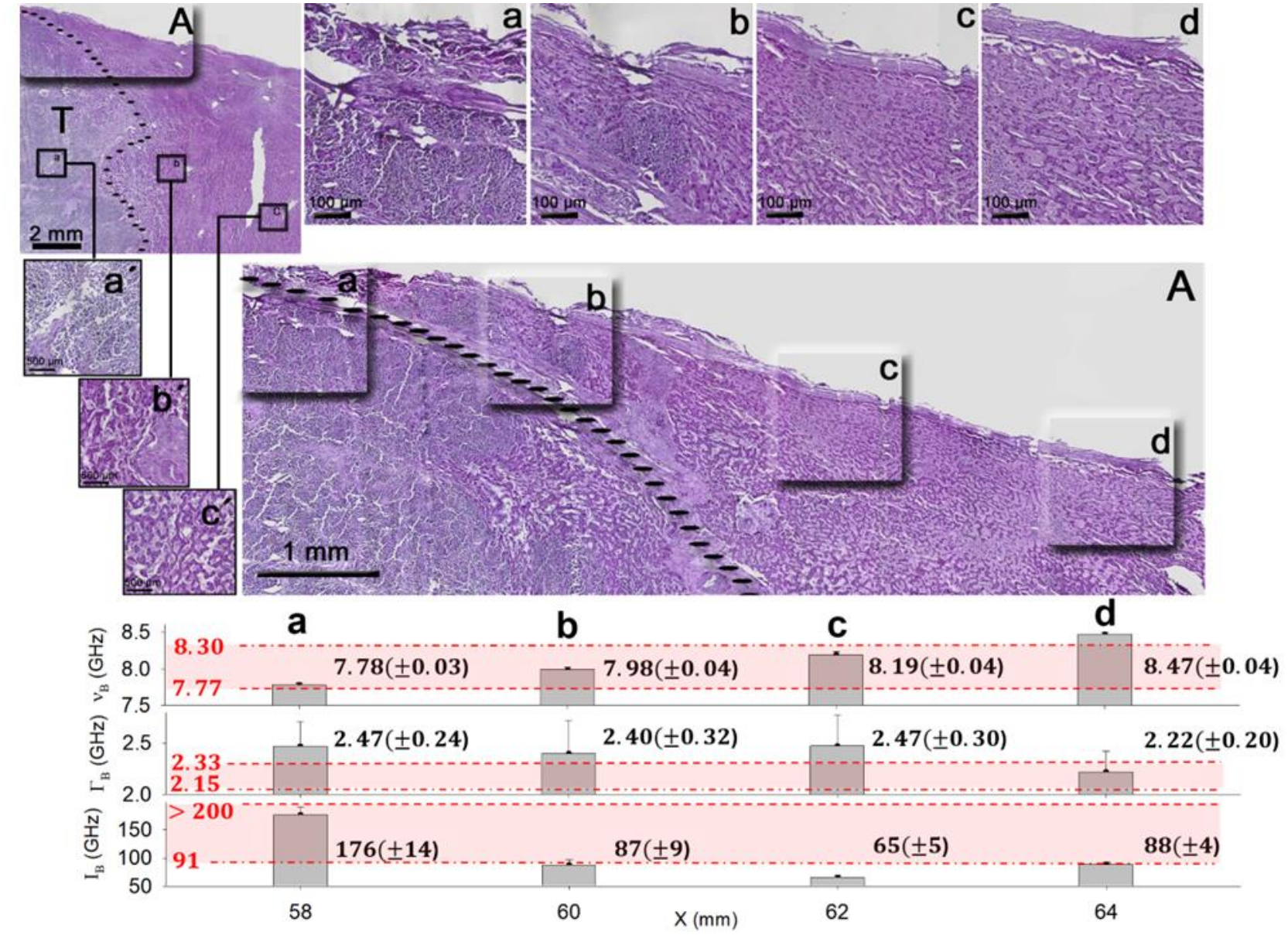
Liver tumor periphery and surroundings: Histological section (H&E staining) showing tumor (T) and adjacent tissue with values of *ν_B_*, Γ*_B_* and I*_B_* at the 4 indicated positions (a-d). Shaded red areas in bar chart plots show the range of values for the respective parameters that are found within tumor for this liver. This suggests that BLS parameters (specifically *ν_B_*and *I_B_*) can also identify tumor adjacent pathological tissue, which is generally desirable to remove during resections, but may not be discernable or resolvable in fluorescent stain and ultrasound measurements. Top-left shows low magnification image with insets a-c showing the more detailed morphology of tumor, tumor-adjacent (pathological), and non-tumor tissue respectively.

To estimate the tumor prediction potential of the BLS pencil-probe, based on the measured BLS-parameters, we fit a logistic regression of the form Logit (*P*) = *α*_1_ + *α*_2_*ν_B_* + *α*_3_Γ*_B_* + *α*_4_*I_B_* to data from samples containing tumors (*P* = 1 at site of tumor; *P* = 0 at distances >1cm from tumors in the same samples). Doing so for all collated samples we obtain a global sensitivity of 81.2%, precision of 81.8%, specificity of 63.1% and overall accuracy of 75.3% (Online Methods; Supplementary Text S2). If we however only consider measurements on a given liver (using points >1cm from tumors as negative, *P* = 0) we obtain a sensitivity of 97.1%, precision of 97.1% specificity of 97.5% and overall accuracy of 97.2% (Supplementary Text S2). The significantly increased specificity of the latter can be seen in plots of the score distributions (Figure 5A) for the two cases (all samples *P*, and a single representative sample *P*_1_).

**Figure 5:**
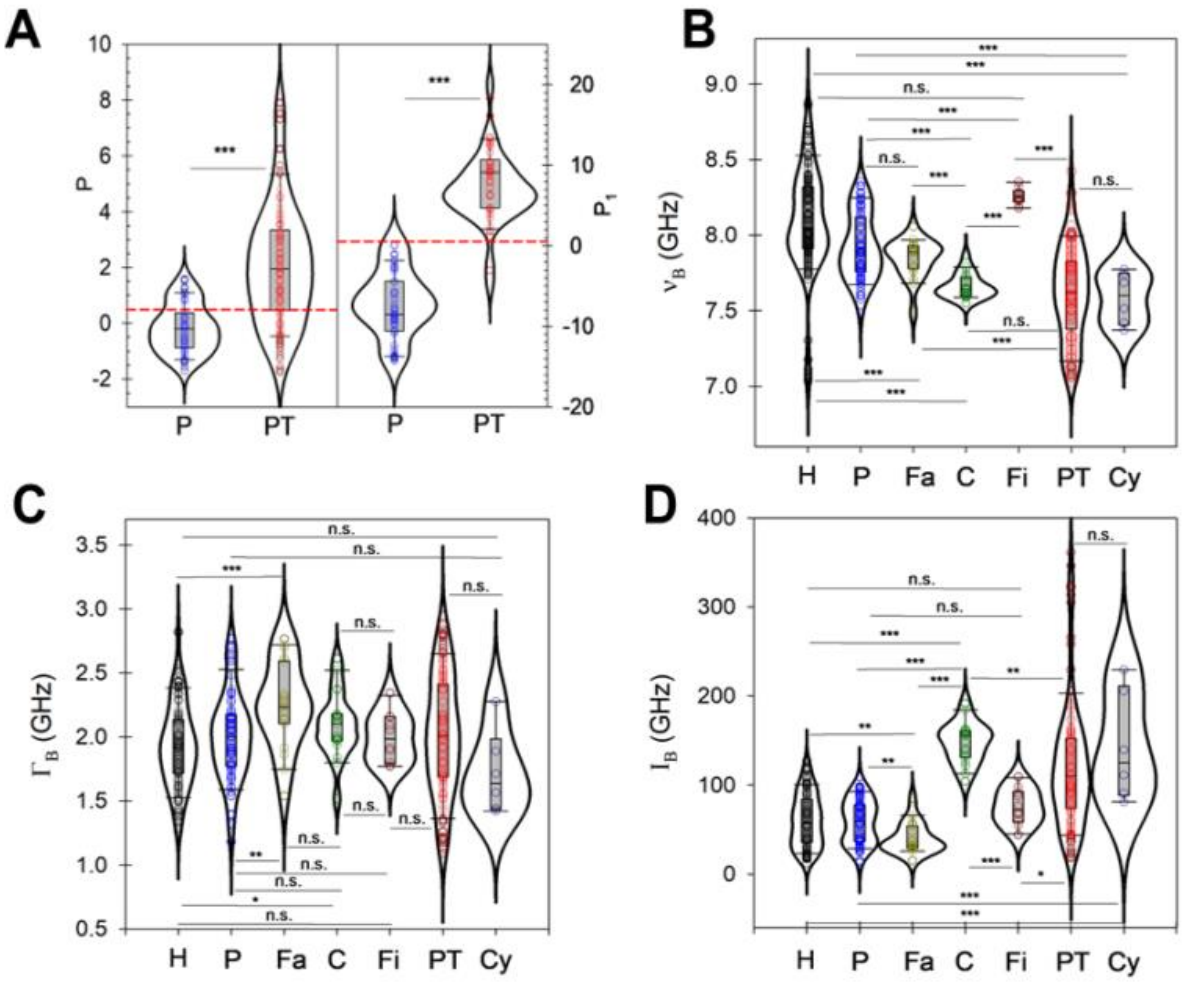
Score distribution for tumor identification and BLS parameters for other tissue states. **A.** Score distribution for all tumor samples P (left) and single tumor sample P_1_ in Figure 2. Threshold set at >0.5 for tumor prediction. **B-D.** *ν_B_*, Γ*_B_* and *I_B_* for different pathological tissue states: H = liver tissue with no visible pathology; P = non-pathological tissue in livers with tumor(s) (>1cm from tumor(s)); Fa=fatty liver tissue; C=cirrhotic tissue; Fi=fibrotic tissue; PT=tumor; Cy=cyst. *** = p<0.001; n.s. = Statistically insignificant based on Mann-Whitney Rank Sum Test. *n_H_* = 132; *n_P_* = 65; *n_Fa_* = 19; *n_C_* = 19;*n_P_* = 10; *n_PT_* = 133; *n_Cy_* = 6. Box plots show 75^th^ percentiles (with line marking median), whiskers = 90^th^ and 10^th^ percentiles.

We further investigated changes in the BLS parameters (*ν_B_*, Γ*_B_* and *I_B_*) in liver samples that exhibited fatty liver tissue, Cirrhosis, Fibrosis and Cysts. The data (consisting of measurements at multiple positions associated with the affected areas on a separate liver for each case) are shown for *ν_B_*, Γ*_B_* and *I_B_* in Figures 5B-5D. The most significant changes in each case with respect to non-pathological tissue are again seen for *ν_B_* and I*_B_*. Using the same logistic regression parameters used for the global discrimination between pathological non-tumor (*P*) and pathological tumor (*PT*) regions, we assess the ability to distinguish the different conditions. With this we are able to differentiate fibrotic and fatty liver (but not cirrhotic liver) from tumors with a high accuracy (Supplementary Figure 1). An independent logistic regression reveals that we are able to differentiate tumors from healthy, pathological non-tumor, fatty, cirrhotic or fibrotic liver tissue, with an overall global sensitivity of 72.9%, precision of 75.2%; specificity of 71.7% and accuracy of 72.4% (Supplementary Text S2), with the low accuracy largely stemming from cirrhotic livers having similar properties to tumors.

Optical transmission measurements of tumor and non-tumor liver sections of different thicknesses (Figure 6A) ranging from 50-150μm (Online Methods) clearly show higher effective transmittance in tumors (attenuation lengths l*_t_* ≈ 170 μm versus l*_nt_* ≈ 102 μm). This is consistent with a reduced optical attenuation, which would result in higher BLS peak intensities.

**Figure 6:**
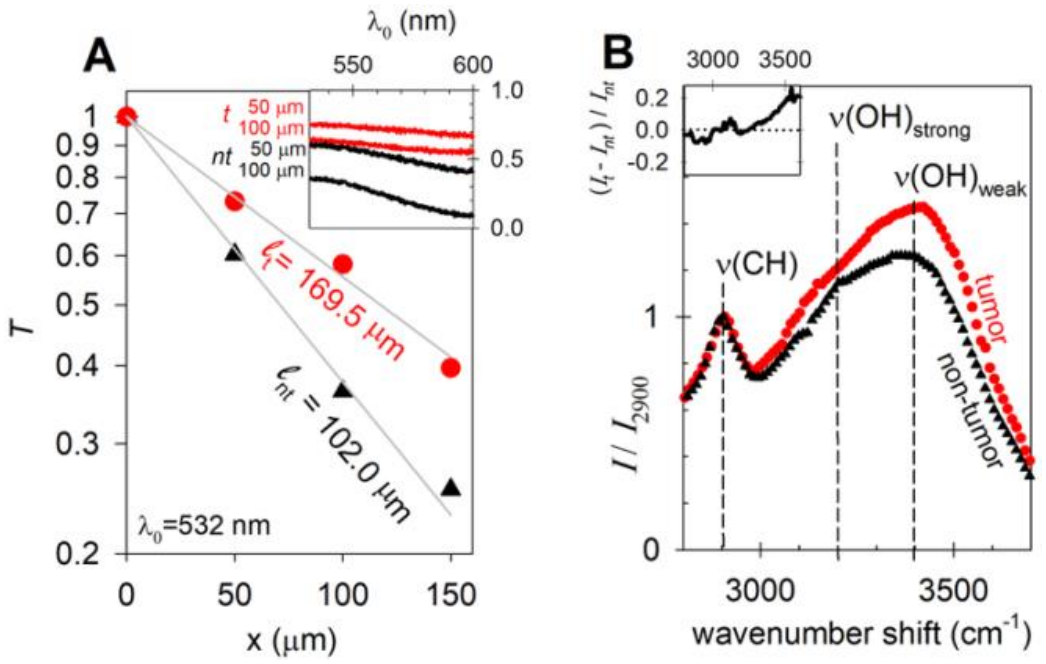
Absorption & Raman spectra in for tumor and non-tumor liver. **A.** Transmission (*T*) of different thickness tumor and non-tumor liver samples (data fit to *T* = *e*^−*x*/l^, l= attenuation length). *Inset*: transmission (*T*) at wavelengths *λ*_0_ = 532 − 600 nm of two different thickness sections (*t* =tumor, *nt* =non-tumor). **B.** OH-stretch modes (*ν* ≈ 3200 cm^−1^ and 3400 cm^−1^) in tumor and non-tumor (normalized to CH-stretch mode at *ν* ≈ 2900 cm^−1^), suggesting increased weakly bound water relative to solid biomatter content in tumor. *Inset:* Relative increase in tumor.

Spontaneous Raman spectroscopy measurements performed using the same probe and laser (Online Methods), in the ∼2700-3800 cm^-1^ wavenumber-shift range (Figure 6B), normalized to the intensity of the CH-stretch peaks at ∼2900 cm^-1^, reveal a clear relative increase in the water associated OH-stretching peaks (at ∼3200-3400 cm^-1^) in tumors compared to non-tumor regions. This apparent increased water content relative to solid-like biomatter in tumors is consistent with a decrease in the BLS frequency shift as discussed below.

Potentially contributing to our BLS measurements is *Glisson’s capsule*, a thin and up to ∼50 μm connective tissue layer surrounding the liver that consists of tightly woven (types-I and -III) collagen and elastic fibers. Its thickness and viscoelastic properties can be expected to change in the vicinity of pathological tissue, due to reduced cross linking and misalignment of fibers^43^. Measurements of liver tumors and non-tumor regions with the Gilsson’s capsule intact and then excised however showed no significant differences (Supplementary Figure 2), suggesting it does not contribute significantly to the observed BLS changes.

## DISCUSSION

The decreased BLS frequency shift in tumors (Figures 1-3) may be suggestive of a decrease in the longitudinal high-frequency elastic modulus *M*′, which scales as *ν_B_* ∝ √*M*′ (Supplementary Text)^16^. This is in contrast to results obtained using lower-frequency elastography techniques, which often show liver tumors to have a higher elastic modulus,^44–46^ and qualitative observations of tumors in general also feeling *stiffer* to the touch during dissection. Past BLS studies on different tumors have reported both decreases^28,34^ and increases^32^ of *ν_B_* in different tumors, with the differences affected by tumor type, tumor environment, diverse biochemical factors, and whether studies were on isolated cancer cells or tumors embedded in a dense extracellular matrix^33,35^.

A decrease in *ν_B_* is qualitatively explainable by noting that the BLS measured *M*′ is distinct from moduli measured using other elastography techniques, and given by *M*^′^ = *K*^′^ + (4/3)*G*′ (where *K*^′^ is the bulk elastic modulus and *G*′ is the shear elastic modulus). In soft matter with high water content, the contribution from water (which does not support shear modes at GHz frequencies) yet has bulk elastic modulus *K*^′^ ≈ 2.2 GPa, can dominate^19^ –even if *G*′ of the solid constituents is significant.^23^ It has long been known that the cytoplasm of tumor cells have a significantly increased water content – measured to be on the order of 5%.^47^ As such a decrease in *ν_B_*, due to a decrease in the effective *M*^′^ to one closer to that of water, can be expected.

This bears out semi-quantitatively. Expressing the longitudinal elastic modulus of the liver using a simple mixing law: 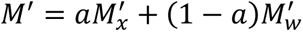 where *a* is the non-water fraction, 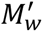 is the modulus of water and 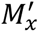 the modulus of everything else. It follows that if the water fraction increases by 5% (i.e. *a* → *a* − 0.05), and assuming 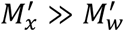 (which is generally a reasonable assumption if 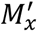 is dominated by solid load bearing structures), the change in the effective *M*^′^ for the tumors relative to that of non-tumorous tissue will be: Δ*M*^′^ ≈ −0.05*M*^′^, i.e. a 5% decrease. Given that *ν_B_* ∝ √*M*′, the expected change in the frequency shift will be Δ*ν_B_* ≈ −0.025*ν_B_* (i.e. ≈2.5%) which comes to a little more than 200MHz, and comparable in magnitude to what is observed (Figure 2C). If one were to assume a Reuss (*iso-stress*) instead of a Voigt (*iso-strain*) -type mixing law, one obtains a slightly larger decrease in Δ*M*^′^ ≈ −0.06 *M*′ (see Supplementary Text S3), which predicts a change in BLS frequency that is quantitatively even closer to the one observed (Figure 2, Figure 3C). The actual solute scaling of effective properties such as *M*^′^ in a simple two-state mixing model will, when applied to biofluids, generally fall somewhere between these two limiting cases (Reuss and Voigt) and depend on the nature of the hydrodynamic interactions of constituents and their structure^48–50^.

The refractive index (*n*) and mass density (*ρ*) of tumors are different and will also affect the BLS frequency shift. For liver tumors specifically *n* (at wavelengths ∼532nm) has been measured to decrease compared to non-tumorous liver tissue from ≈ 1.38 to 1.37 - extrapolated from total internal reflection studies^51^. *ρ* of liver tumors is also smaller than non-tumorous liver tissue^52,53^ and can be estimated from direct measurements^52,53^ to decrease from ≈ 1050 kg/m^3^ to 1030 kg/m^3^. Since *ν_B_* ∝ *n*/√*ρ* the effect on *ν_B_* from changes in *n* and *ρ* would be a *decrease* of ≈0.2% in tumors, which is more than an order of magnitude smaller than we observe, and thus can be expected to contribute negligibly. The similar changes in all BLS parameters observed for tumors and liver cysts (which are effectively water filled pockets) (Figure 4B-4D; Supplementary Figure1) is also consistent with water playing a primary role.

That we also see statistically significant differences in *ν_B_*, albeit to a lesser extent, in pathological livers away from tumors could reflect unidentified tumors but also a global build-up of water or restructuring of the tissue. There is strong evidence for the former occurring in the liver^47^ also as a result of distant (malignant) tumors.^54^ The changes in *ν_B_* may also be due to changes in 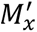 for tumors, which is associated with constituents with slower characteristic relaxation times, as well as restructuring of scaffolds and changes in their hydration properties.

That one does not see a notable difference in the BLS linewidth is in some sense unexpected, as this often shows prominent changes in pathologies including cancers^55^. This is however, at least qualitatively, also explainable. At lower frequences, tumors generally have a higher shear viscosity.^56,57^ Unlike the elastic properties, at GHz frequencies this is weakly felt (since absorption peak maxima associated with characteristic relaxation processes of non-water structures and water can be expected to be decades lower and higher than the frequencies probed by BLS respectively). Increasing the water content can thus be expected to have less of an effect on the BLS linewidth. It is also possible that other factors such as changes in the multiple scattering contribution^58^ (the transparency of tumors is notably different from non-tumorous tissue –Figure 6A) counter any changes, although this is less likely since we are measuring very close to the surface in all cases.

In regard to the changes in the BLS scattering intensity, this is inversely proportional to the longitudinal elastic modulus. The modest decrease of *M*′ in tumors cannot however account for the ∼40% increase in *I_B_* (e.g. Fig. 2-3). The intrinsic intensity of the BLS peaks is also dictated by how the refractive index scales relative to the mass density, an estimate thereof however shows that this would cause a slight (≈ 5.5%) *decrease*, rather than an *increase*, of *I_B_* in tumors (see Supplementary Text S4).

We attribute the increased *I_B_* to the increased hemoglobin absorption at 532nm in liver tissue away from tumors.^59^ This effectively decreases both the photon-phonon interaction time and volume, decreasing the BLS signal strength away from tumors. That we do not see a significant increase of *I_B_* in pathological tissue away from (but in vicinity of) the tumor -compared to the changes observed for *ν_B_*-is consistent with this picture. It is also supported by the increased absorption measured in non-tumor versus tumor samples (Figure 6A), with the larger effective interaction volume qualitatively resulting in such an increase. The intensity dependence of the BLS peaks will scale as ∼ l(1 − *e*^−2*z*/l^) with respect to the attenuation length (l) and axial confocal detection distance (*z*). Inserting the values for l (see above and Figure 6A) and the confocal detection distance *z* (Online Methods) for tumors and non-tumorous tissue, we obtain an increase in amplitude of the BLS peaks of 36%, quantitatively consistent with what is observed (Figures 1-4). The BLS peak intensity will also depend on the elasto-optic coupling strength (*p*), which will scale as *I_B_* ∝ *p*^2^. To what extent this changes in tumors is unknown and challenging to extract, but one can expect the changes to be modest in comparison to those of absorption, which is able to account for most of the change in intensity.

Taken together, the observed changes in the BLS measured parameters can be explained by differences in water content and optical absorption. While this might seem unconnected to mechanics, the presence of water is in of itself directly linked to cell and tissue mechanical properties,^60,61^ and a scaling thereof with water content should not be surprising. It is also acutely sensitive to the hydration dynamics and the ratio of (“free”) weakly versus strongly bound water.^62,63^ While the former has a very fast structural relaxation time (∼1ps) -which will occur at frequencies far above those probed by BLS, strongly bound water has significantly longer relaxation times (up to ∼100ps) that is much closer to the frequencies measured by BLS.^64^ There is ofcourse no hard delineation between “free” and “bound” water, and a more accurate picture is that of a continuous spectrum between “weaker” and “stronger” bound water. An increase in weaker bound water fraction can be expected to manifest itself as a decrease in the BLS frequency shift and vice versa. Tumors are known to be associated with an increase in weaker bound “free” water (which is directly tied to the effectiveness of Magnetic Resonance Imaging (MRI) in their identification),^65^ that our observations are consistent with. That we do not see a notable change in the linewidth would suggest this is not at the expense of strongly bound water -which would be expected to cause a broadening of the linewidth on account of its structural relaxation rates being comparable with BLS frequencies.^64^

This picture is consistent and supported by the Raman spectra (Fig 6B), where we see a clear increase in the ∼3400 cm^-1^ Raman peak (associated with “weaker” bound water) relative to the peak at 3200 cm^-1^ (associated with more strongly bound water) for tumors. These Raman peak changes are not as pronounced as those reported for some other tumors (e.g. oral cancer),^66^ however follow the same trend, and are consistent with the changes in the BLS spectra that suggest increased weakly bound water relative to solid biomatter in a given volume (for which the CH-stretching peak at ∼ 2900 cm^−1^ served as a coarse benchmark in our case) in tumors. A full quantitative analysis of the water content from the Raman spectra is challenging due to uncertainties in the baseline, and thus not pursued here. We note however, that since spontaneous BLS can potentially be performed more than an order of magnitude faster than spontaneous Raman spectroscopy (with the same laser intensities and acquisition times), this positions BLS as a powerful tool for identifying water state and content in tumorous tissue, which in light of the above may serve as a useful label-free high-resolution optical readout in resection surgery.

In regard to the BLS probe design, there are many practical parameters that might be optimized prior to clinical trials, including the lateral collection area, optimum laser power and exposure times. While *ν_B_* and Γ*_B_* can readily be compared between measurements, doing so for I*_B_* is more challenging, as it is a relative quantity, that will depend on the coupling efficiency of the probe, laser intensity and probing volume/angles at the sample. To be a useful diagnostic parameter, appropriate reference measurements are also essential, which in practice might involve measurements on a reference calibration sample before/after or in tandem to each measurement.

Acceptable laser intensities and acquisition times are also a practical issue in regard to translational potential. While we were especially careful not to use intensities/exposure times that altered the BLS spectra (Supplementary Figure 4; Online Methods), these may need to be further reduced for routine clinical implementation. Current and ongoing studies are focused on using both 660nm and 780nm lasers which measure comparable BLS parameters to those obtained at 532nm in this study, but allow for increased laser powers on account of reduced tissue heating/phototoxicity (at the expense of reduced scattering cross-sections).^67^ To this end a tissue specific “sweet spots” will need to be identified.

Variations of BLS spectroscopy, including stimulated,^68,69^ heterodyne,^70,71^ Rubidium cell locked,^72^ time-resolved,^42,73^ etc. may also in practice prove favorable if some of the technical and practical challenging for implementing these in a hand-held or robot-integrated probes can be overcome. The observation that *I_B_* provides a large discriminatory weighting (see above), might potentially be exploited in 2-frequency gain BLS^74^ (given that the linewidth is affected to a limited extent, and a dual-frequency reading can encode changes in both the frequency shift and intensity). In regard to the usefulness of *I_B_* compared to the easier to measure elastic scattered light, we note that *I_B_* will be significantly less sensitive to parasitic reflections from the very large static refractive index mismatches.

Concerning the identification of the malignancy of tumors: lower frequency elastography studies have shown malignant tumors to be significantly stiffer than benign tumors,^46^ with non-metastatic tumors stiffer than metastatic ones.^45^ This might also be potentially reflected (albeit with distinct trends) in the BLS-regime, however for the application of resection surgery, is practically of secondary relevance, as this is typically determined prior to surgery (via e.g. contrast enhanced MRI) which can identify if tumors are malignant or benign and thus to be operated on. As such addressing margins versus malignancy is of primary interest here.

The results presented in this study serve as a starting point for clinical implementation of BLS in liver tumor resection surgery. While changes in BLS parameters for tumors relative to surrounding tissue for a given liver are highly significant (sensitivity, specificity and precision > 97%), absolute cross-sample accuracy, while still having a high sensitivity and precision, have a relatively low specificity. This can be addressed by performing reference measurements on the same liver in identified tumor free regions (pre-defined from ultra-sound). A practical workflow for the implementation of the pencil-probe is presented in Figure 7, where calibration measurements on non-tumorous regions of the same liver are used as reference measurements. The accuracy can also be expected to get a large boost by performing parallel correlative measurements through the same probe (with the same probing laser) of the Raman scattering signal,^75^ and potentially also temporal-correlation based microrheology, and refractive index measurements (by e.g. selectively altering fibers used for excitation and detection to alter scattering angle).^76^ The probe design is such that it also in principle allows for angle resolved measurements that can give insight into the dispersion and the BLS-regime mechanical anisotropy^50^ and which can be expected to also be perturbed in tumors.^12^

**Figure 7:**
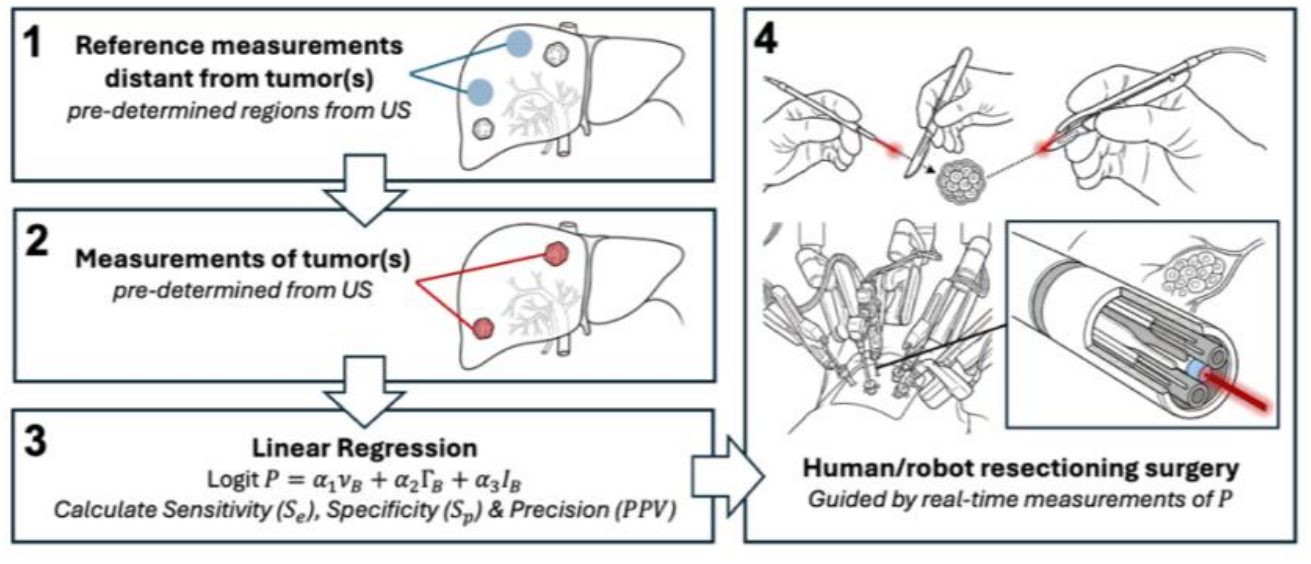
Possible workflow for implementation of BLS probe in resection surgery. Registration measurements (1 & 2) establish selection criteria (3). Real-time evaluation of *P* guides resection surgery (4). *Inset:* artistic rendition of probe head combined with other sensors. (Schematics of liver, probe & robotic surgery rendered by Google Gemini from provided sketches).

Our studies demonstrate the potential for BLS probes in resection surgery for liver tumors, but also bear relevance for other tumors. The interpretation of the measured parameters is discussed, is however we believe in this case secondary to its usefulness given that, as with other techniques such as Optical Coherence Tomography, there is not a single molecular-scale property responsible for the observed changes/contrast. It is worth emphasizing that the BLS spectra, while providing insight into microscopic mechanics, offers a unique contrast that is often unrelated to the quasi-static mechanics and chemistry separately, but rather gives insight into the connection between the two. From a reductionist perspective this is frustrating, however does not need to hinder its clinical implementation, and careful translational studies can accumulate valuable data for understanding the biophysics underlying observed changes. Here we attempt to address both the practical implementational and interpretational aspects of using BLS probes for identifying liver tumors with a high spatial resolution in near real-time, hopefully providing ground for both to stand, build and move forward on in regard to clinical translation.

## ACKNOWLEDGEMENTS

We thank Hatixhe Ejupi und Hilal Soylu for assistance in preparing and processing histological sections, and acknowledge funding from the EU - Recovery and Resilience Facility (RRF) and the Medical University of Vienna. No funding sources had any role in the writing of the manuscript or the decision to submit.

## AUTHOR CONTRIBUTIONS

JI, KS, PB, AM, PP and KE, performed experiments and associated analysis. WJW and KE supervised research. KE wrote manuscript with input from all authors.

## ONLINE METHODS

### Specimens

Liver specimens of 20 body donors (12 male, 8 female) were harvested from the cadavers of human body donors who had voluntarily provided written informed consent during lifetime to donate their dead bodies for science and teaching. Their mean age was 81.1 ± 11.3 years, mean body weight 71.05 ± 31.8 kg, mean height 172,06 ± 8,5 cm, and mean body mass index 24 ± 11 kg/m^2^. In 10 livers, macroscopic inspection revealed circumscriptive and whitish alterations immediately below the surface. These were identified as liver tumors. The other 10 specimens had no discernable pathologies or a documented medical history of liver disease.

### Dissection

For extracting the liver, the abdominal cavity was opened by an arc-shaped incision along the right costal margin. The falciform, round, coronary, triangular, hepatotastric ligments and, if present, hepatocolic attachments were cut near the liver tissue. The hepatic portal vein, proper hepatic artery and common bile duct were exposed in the hepaticoduodenal ligament, ligated and cut. Finally, the inferior vena cava was transected at the suprahepatic and infrahepatic levels and the liver with attached gallbladder was removed *en bloc* (Supplementary Figure 3). All extracted livers were placed in jars filled with PBS solution and immediately used for measuring.

### BLS pencil probe

The hand-held pencil confocal probe (Figure 1a) consisted of a ≈ 6*mm* diameter stainless steel tube, about the length of a pencil (≈ 100*mm*), coupled to a fiber bundle consisting of 7 multimode fibers (200*μm* core, *NA* = 0.22) hexagonally arranged, as shown in the inset of Figure 1a. Of these, 1 of the fibers were used to deliver light to the sample, and 6 to collect the scattered light from the sample to be analyzed using a BLS spectrometer (as indicated in Figure 1a).

The probe tip itself consisted of two lenses serving effectively as a tube lens (to collimate the light coming into the probe from the laser and to focus the collected scattered light back into the fibers) and an objective/focusing lens (to focus light onto the sample and to collect and collimate scattered light from the same position of the sample). These are chosen to demagnify an image of the central fiber onto the sample, while at the same time assuring that the laser light is effectively coupled into the other fibers. This is achieved by using *f* = 10*mm* (tube) and *f* = 25*mm* (focusing) lenses, separated by ≈ 5*mm*. These are positioned such that the tip of the probe coincides with the probed focal spot. The result is that one probes an effective ≈ 500*μm* (lateral diameter) focal spot on the sample with a “confocal” axial resolution (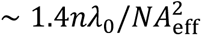 where *λ*_0_ is wavelength) of 100 − 200*μm* (for *n* ≈ 1.38, see Main Text). Given the opacity of liver tissue, this depth of field is only partially realized (see e.g. Figure 6A). The non-4f design in practice allows for higher collection efficiency in scattering tissue, and optimized for maximal throughput. While a higher (lateral) resolution is also easily achievable (by e.g. decreasing the focal length of the objective/focusing lens), this is in our case counter-productive in that one might inadvertently miss local pathological features in heterogeneous tissue, and ≈ 500 μm is considered optimum given the smallest surgical tumor margins that can be realizable reliably during (human) surgery are on the order of 1 mm. The effective NA of this configuration (corresponding to the maximum scattering angle measured) comes to 0.1 − 0.2, and as such finite-NA broadening^16,77^ can be considered insignificant (resulting in a fraction of a percent change in both *ν_B_*and Γ*_B_*).

The fiber bundle was split into two, with one part going to the laser (532nm, Flamenco, Cobolt/Hübner Photonics, Germany), and the other to a spectrometer (6-pass HD Tandem Fabry Perot (TFP), Table Stable Ltd., Switzerland). Prior to entering the spectrometer, the collimated beam consisting of the collected light coming out of the fibers was resized using a relay lens system, before being focused onto the entrance hole of the spectrometer. The mirror spacing and scan range of the spectrometer were adjusted to be 3 mm and 350 nm respectively, giving a spectra range of just over 25 GHz. Given the spectral range is absolutely calibrated for TFPs, there is no need for calibration sample measurements, although water measurements were performed during sessions (before and after) to assure the ambient temperature and fiber coupling efficiency had not changed, and the measured quantities (*ν_B_*, Γ*_B_* and I*_B_*) can all be quantitatively compared.

### BLS measurements

A TFP spectrometer^75^ versus a VIPA based spectrometer^25^ were used because: (A) the high opacity of liver tissue (see e.g. Figure 1b and Supplementary Figure 3) meant the elastic scattering contribution is very significant, and challenging to suppress cleanly. With optimized elastic filtering these measurements are also feasible with a VIPA spectrometer, but more challenging. (B) For the purpose of these characterization measurements we want the highest possible spectral resolution to obtain the most accurate classification data, and test the in-principal feasibility of BLS probes and resolution requirements for identifying meaningful spectral differences. The 6-pass TFP HR can be considered the “Gold Standard” in this regard^16^. Once parameters of most interest/relevance have been established, future studies can be performed with e.g. VIPA-based or other spectrometers,^25^ which can be designed to have a smaller footprint, reduced overall laser exposure, and potentially faster real-time readout.

Measurements were performed at lab temperature (22°C), by holding the probe in contact with the sample (where the laser spot is focused) and acquiring the spectra for a recorded number of cycles (scans of the TFP mirrors) based on the strength of the signal required to obtain good photon statistics (typically several seconds). Laser power at the sample (tuned via a graded neutral density filter wheel in front of the laser) and measured with a power meter at the output of the probe, was kept the same for all measurements.

Test measurements for different numbers of cycles at the same powers on both healthy and pathological samples (at and away from tumors) confirmed that the applied laser exposure for the maximum amount of cycles used did not cause any changes in the BLS measured parameters (e.g. due to laser exposure, tissue damage)-see Supplementary Figure 4. The total number of cycles was always kept safely below this maximum beyond which adverse effects were observed. The linear increase in the BLS peak intensity and negligible changes in the frequency shift and linewidth confirmed this (Supplementary Figure 4). This guaranteed favourable photon statistics and the highest resolution spectra for all measurements, while also assuring that laser exposure did not adversely affect the measured BLS parameters. Spectra was normalized to the number of TFP cycles, thus allowing us to also quantitatively compare the BLS peak intensity.

During measuring, the liver sat in a shallow pool of PBS. Its upper surface was sprayed with PBS between measurements to assure hydration levels do not alter (which are known to cause significant differences in BLS spectra).^19,20,49^ Following each measurement, the precise position of the measurement was marked with a numbered flag-pin (Figure 1b) and photo-documented. Calibration spectra of pure water (*ν_B_*, Γ*_B_* and I*_B_*) kept at room temperature was measured at the beginning/end of measurements to confirm alignment of the setup (*ν_B_*, *I_B_*), fiber coupling efficiency (I*_B_*), and assure us that the temperature of the samples was the same and stable.

### Data Analysis

Acquired BLS spectra were fitted using the *Treat* module from the *HDF5_BLS_treat* Python library.^78^ Due to the extremely high finesse and resolution of the TFP spectrometer, deconvolution with the instrument response function was omitted from the pipeline. The Stokes and anti-Stokes peaks were fitted with a Damped Harmonic Oscillator (DHO) with a linear background term. The output parameters were the BLS peak frequency, BLS linewidth and BLS peak intensity, together with the variance on the fit of the extracted parameters (following previously published estimation methods)^79^ as well as the chi-squared. Fitting algorithms and codes are publicly available.^16,78^ We note that while alternative approaches have been proposed to analyze complex BLS spectra in heterogeneous media,^29,80,81^ these are not warranted as a single DHO generally provides a perfect fit to the measured peaks. Statistical analysis and plotting of data was performed using Sigmaplot (Systat Software GmbH, Germany). Significance of correlations in the Spearman Rank Order Correlation coefficient (*ρ*) tests were set by P < 0.05.

### Histological Analysis and Staining

Microscopic examination of the tissue samples was performed following paraffin embedding and Hematoxylin and Eosin staining according to standard protocol. Briefly, tissue samples were fixed overnight in 4% paraformaldehyde (PFA) at room temperature, washed in phosphate-buffered saline (PBS), and dehydrated through a graded ethanol series (70%, 80%, 96%, and 100%; 2–3 hours per step). The samples were cleared in N-butanol (Sigma-Aldrich, Darmstadt, Germany), infiltrated with liquid Histosec® (Merck, Darmstadt, Germany), and embedded in Histosec® blocks, with the proximal and distal orientations clearly marked.

After hardening overnight, 6 *μ*m thick sections were cut using a rotary microtome (Leica RM 2055; Leica Instruments, Nussloch, Germany). Sections were flattened in a warm water bath, mounted on glass slides, and stained using a standard Masson’s trichrome protocol with Fast Green dye. Micrographs were acquired using an Olympus VS120 Virtual Slide Microscope (Olympus Corporation, Tokyo, Japan) and processed using ImageJ software (Version 1.54p; National Institutes of Health, Bethesda, MD, USA).

### Transmission measurements

Approximately 10 mm cubes of tissue were dissected from fresh liver (at sites of tumor and macroscopically normal parenchyma located > 2cm from any tumor). Specimens were simultaneously frozen and embedded in OCT (Optimal Cutting Temperature) compound in Isopentane on dry ice. The OCT embedding preserves tissue architecture and provides structural support during cryosectioning. Serial cryosections of 50 μm, 100 μm and 150 μm nominal thickness were cut at -18°C using a cryostat (Leica Biosystems, Nussloch, Germany), mounted on Super-Frost Plus slides, and stored at -80 °C. Prior to measurements, the respective slides were thawed at room temperature for 30 minutes and immersed in PBS (Phosphate-Buffered Saline) for 10 minutes (to remove residual OCT compound). This assured us that the optical properties are as close as possible to those of unprocessed (fresh) tissue.

Optical transmission measurements were performed by mounting samples on a slide holder illuminated from below by a collimated xenon arc lamp with a 550/100 nm interference bandpass filter. Transmitted light was collected above the sample using the pencil-probe (see above), this time fiber-coupled to a calibrated grating spectrometer (Ocean Optics), and analyzed in the *λ*_0_ ≈530–600 nm. After dark-frame subtraction, the transmission spectrum was referenced to a matched blank (plain glass slide with an equivalent mounting geometry), and the ratio of sample to reference intensity at each wavelength was calculated to obtain the transmission (*T*).

### Raman spectroscopy measurements

Measurements of the Raman spectra around the OH-stretching bands (3000-3600 cm^-1^), were performed on fresh liver samples immersed in PBS using the hand-held probe in the same manner as the BLS measurements (back-scattering, with excitation and detection via different optical fibers). Tumor and non-tumor regions were measured, with the latter regions defined as being away from any tumorous tissue by >2cm. The illumination was the same single-mode 532nm laser as with the BLS measurements. For the detection the signal was outcoupled from the fiber, passed through a 535 nm long-pass interference filter, recoupled into a multimode fiber and sent to a calibrated high-resolution grating Raman spectrometer (Ocean Optics). Twenty independent 1 second-exposure time measurements with a laser intensity at the sample of 20 mW were averaged following dark-frame subtraction (measured with shutter closed), for both the tumor and non-tumor regions. Spectra in initial and final frames were checked to be comparable in the 2500-3500 cm^-1^ range, confirming no changes in hydration during the course of measurements. Broad fluorescence background was removed via a Whittaker-type penalized least-squares baseline (asymmetric weighting, with negligible curvature across the ∼3200–3400 cm⁻¹ band). The spectra for tumor and non-tumor regions were then each smoothed (using a zero-phase Savitzky–Golay filter, 20 cm^-1^ window, polynomial order 3), normalized with respect to the CH-stretching peak maximum intensity near 2900 cm^-1^, to show the apparent hydration relative to biomass, and plotted together to illustrate differences in the OH-stretching bands.

