## Supplementary Text and Figures for "Identification of liver tumor margins by mechano-optical signatures using pencil-sized Brillouin light scattering probes"

* Equal contributions
** kareem.elsayad@meduniwien.ac.at


#### Content


**Supplementary Text**

S1. *Calculated Brillouin Light Scattering Parameters* ... p1
S2. *Predicted probabilities for tumor identification based on linear regression* ... p1
S3. *Voigt mixing prediction for 5% increase in water content* ... p3
S4. *Brillouin Scattering peak intensity* ... p3

**Supplementary Figures**

Supplementary Figure 1: *Linear regression scores for different liver pathologies* ... p5
Supplementary Figure 2: *BLS parameters with and without Gilsson’s capsule* ... p6
Supplementary Figure 3: *Photographs of resectioned livers* ... p7
Supplementary Figure 4: *Scaling of BLS parameters with number of TFP cycles* ... p8

### SUPPLEMENTARY TEXT:

#### S1: Calculated Brillouin Light Scattering Parameters

The Brillouin light scattering fitted frequency shift $\nu_B$ is related to the longitudinal acoustic velocity $V$ via the follow relation:

$$\nu_B = (q/2\pi)\, V$$

where the scattering wavector ($q$) is defined in terms of the scattering angle $\theta$ (~0 in backscattering), $n =$ refractive index, and $\lambda_0 =$ free space probing light wavelength:

$$q = (4\pi n/\lambda_0)\cos(\theta/2)$$

The *Longitudinal Storage Modulus* ($M'$) can be obtained from the acoustic velocity ($V$) via:

$$V = \surd(M'/\,\rho)$$

where $\rho$ is the mass density in the interaction volume. The line width ($\Gamma_B$) can be used to calculate the *Longitudinal Loss Modulus* ($M''$) via:

$$M'' = M'\Gamma_B/\nu_B$$

#### S2: Predicted probabilities for tumor identification based on linear regression

The specificity, sensitivity and overall accuracy of identifying tumors was calculated using all samples that contained tumors, considering measurements at sites of tumors and away from tumors as described in Main Text and Online Methods. A Logistic regression fit of:

$$\text{Logit}\,(P) = \alpha_1 + \alpha_2\nu_B + \alpha_3\Gamma_B + \alpha_4 I_B$$

assigning $P = 1$ at sites of tumors and $P = 0$ at sites >1cm away from tumors, gave $\alpha_1 = 19.784$, $\alpha_2 = -2.654$, $\alpha_3 = -0.172$, and $\alpha_4 = 0.0240$, with a Pearson Chi-square Statistic of 153.899 ($P = 0.983$). The threshold for classification was set at 0.5, resulting in the following *Confusion matrix* (TP= True Positive, FN= False Negative, TN= True Negative, FP= False Positive):

| | *Predicted tumor* | *Predicted non-tumor* |
| --- | --- | --- |
| *tumor* | 108 (TP) | 25 (FN) |
| *non-tumor* | 24 (FP) | 41 (TN) |

From this we can readily calculate the *Sensitivity* = $TP(TP + FN)^{-1} =$ 81.2%; *Precision* = $TP(TP + FP)^{-1} =$ 81.8%; *Specificity* = $TN(TN + FP)^{-1} =$ 63.1%; *Accuracy* = $(TP +$

$TN)(TP + TN + FP + FN)^{-1} = 75.3\%$. The specificity increases to over 80% if one includes the healthy tissue in the analysis. This suggest we might potentially be sensitive to hidden tumors (e.g. Figure 2, red arrows) or otherwise pathological tissue. Considering only a single liver tissue we can achieve a sensitivity, precision and sensitivity that is far larger (see below).

*Example case for a single tumorous liver tissue (Figure 2):* For the logistic regression fit we obtain $\alpha_1 = 249.016$, $\alpha_2 = -33.708$, $\alpha_3 = 10.542$ and $\alpha_4 = -0.0138$, with a Pearson Chi-square Statistic of 24.127 ($P = 1.000$). Again, setting the threshold for classification at 0.5, results in the following confusion matrix*:*

| | *Predicted tumor* | *Predicted non-tumor* |
|---|---|---|
| *tumor* | 33 (TP) | 1 (FN) |
| *non-tumor* | 1 (FP) | 39 (TN) |

which gives a *Sensitivity* $= 97.06\%$; *Precision* $= 97.06\%$; *Specificity* $= 97.5\%$; *Accuracy* $= 97.2\%$

*Discrimination of tumorous liver tissue (P=1) from all non-tumorous pathological liver tissue (including fatty liver, cirrhotic and fibrotic liver tissue) (P=0):* For the logistic regression fit we obtain $\alpha_1 = 22.427$, $\alpha_2 = -2.885$, $\alpha_3 = 0.361$ and $\alpha_4 = 0.00942$, with a Pearson Chi-square Statistic of 231.724 ($P = 0.655$). Setting the threshold for classification at 0.5, results in the following confusion matrix:

| | *Predicted tumor* | *Predicted non-tumor* |
|---|---|---|
| *tumor* | 97 (TP) | 36 (FN) |
| *non-tumor* | 32 (FP) | 81 (TN) |

which gives a *Sensitivity* $= 72.9\%$; *Precision* $= 75.2\%$; *Specificity* $= 71.7\%$; *Accuracy* $= 72.4\%$.

The Spearman Rank Order Correlation coefficients (ρ) between the the different measured BLS parameters of non-pathological and pathological liver tissue (with tumors) - data in Figure 4, are as follows:

| **Healthy** <br> ($n = 132$) | $\nu_B - \Gamma_B$ | $\nu_B - I_B$ | $\Gamma_B - I_B$ |
|---|---|---|---|
| *P*-value | <0.001 | <0.0001 | 0.828 |
| $\rho$ | 0.294 | -0.639 | 0.345 |

| **Pathological** <br> (>1cm from tumor) <br> ($n = 65$) | $\nu_B - \Gamma_B$ | $\nu_B - I_B$ | $\Gamma_B - I_B$ |
|---|---|---|---|
| *P*-value | 0.286 | 0.227 | 0.345 |

| | | | |
|---|---|---|---|
| $\rho$ | 0.134 | -0.152 | 0.0828 |

| **Pathological**<br>(at tumor)<br>($n = 133$) | $\nu_B - \Gamma_B$ | $\nu_B - I_B$ | $\Gamma_B - I_B$ |
|---|---|---|---|
| *P*-value | 0.784 | <0.0001 | <0.02 |
| $\rho$ | 0.024 | -0.538 | 0.207 |

#### S3: Voigt mixing prediction for 5% increase in water content

Using the nomenclature introduced in the Main Text, and writing the non-tumor and tumor elastic moduli as $M'_{PT}$ and $M'_T$, we can write:

$$\frac{1}{M'_{PT}} = \frac{1-a}{M_w} + \frac{a}{M_x} \approx \frac{1-a}{M_w}$$

$$\frac{1}{M'_T} = \frac{1-a+0.05}{M_w} + \frac{a-0.05}{M_x} \approx \frac{1-a+0.05}{M_w} = \frac{1}{M'_{PT}} + \frac{0.05}{M_w}$$

where we have assumed $(1-a)M_x \gg aM_w$. From this it straight away follows that:

$$\Delta M' = M'_{PT} - M'_P = -0.05\left(M'_{PT}/M'_w\right)M'_P = -0.05\left(\nu_B^{(PT)}/\nu_B^{(w)}\right)^2 M'_{PT}$$

Here the subscripts and superscripts *PT* and *P*, as in Main Text, refer to pathological liver tissue at the site of a tumor and >1cm away from any tumors. Taking $\nu_B^{(PT)} \approx 8.15\ \mathrm{GHz}$ and $\nu_B^{(w)} \approx 7.46\ \mathrm{GHz}$ gives $\Delta M' \approx 0.06M'$, i.e. a $\approx 6\%$ increase.

#### S4: Brillouin scattering peak intensity

The intensity of the BLS peaks will scale as $M'^{-1}$, however this can in of itself not quantitatively account for the significant increase in the scattering intensity. The dependence of the scattering intensity on the refractive index ($n$) and mass density ($\rho$) can be estimated as follows: The Brillouin scattered electric field will scale as:

$$\boldsymbol{E_{BLS}} \propto \rho \frac{\partial \epsilon}{\partial \rho}$$

where $\epsilon = n^2$ is the electrical permittivity. Relating the refractive index to the mass density via the Lorentz-Lorenz relation, *viz*.

$$\frac{n^2-1}{n^2+2} \propto \rho$$

we obtain $\boldsymbol{E} \propto (n^2-1)(n^2+2)$. Noting that the total number of scattered photons $N_{BLS}$ in the BLS peak will scale as $N_{BLS} \propto |\boldsymbol{E_{BLS}}|^2$, and that for a DHO we can to a first approximation take the total number of photons as being proportional to the peak amplitude coefficient ($A$) multiplied by the linewidth ($\Gamma_B$), i.e. $N_{BLS} \propto A \cdot \Gamma_B$, it follows that the amplitude of the BLS peak will scale as:

$$A \propto (n^2 - 1)^2 (n^2 + 2)^2 / \Gamma_B$$

Given that changes in $\Gamma_B$ for tumors were not significant (Figure 4D), the amplitude of the BLS peak will scale, with respect to $n$ and $\rho$, as: $\sim (n^2 - 1)^2 (n^2 + 2)^2 \rho^{-1}$. Inserting the literature values for $n$ and $\rho$ in tumorous and non-tumorous liver tissues (see Main Text), this predicts the *opposite* trend to what is observed, i.e. a $\approx 5.5\%$ *decrease* in BLS peak amplitude (versus the observed $\sim 40\%$ increase).

### SUPPLEMENTARY FIGURES:

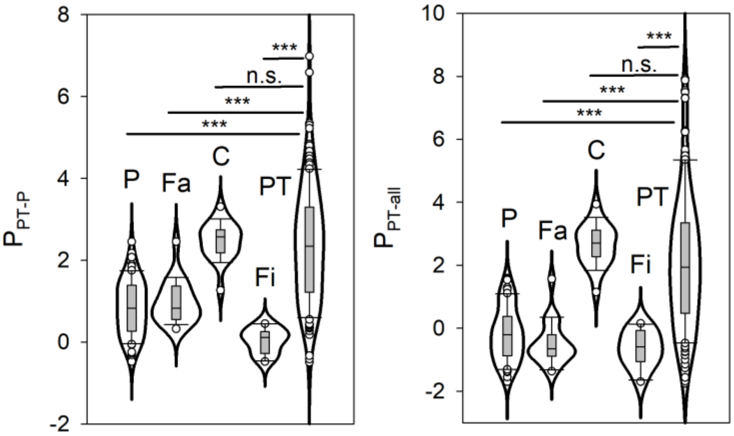


**Supplementary Figure 1: Linear regression scores for different liver pathologies.** *Left:* Score for different liver tissue pathologies obtained from linear regression of tumor regions ($P=1$) and non-tumor regions ($P=0$) in tumorous pathological tissue (see Supplementary Text S2). *Right:* Scores from linear regression of tumor regions being assigned P=1, and *all* other tissue (healthy, non-tumor cirrhotic, fibrotic, fatty liver, cysts) assigned $P=0$. Labels on plot: “P” = non-tumor tissue in liver with tumor(s) (>1cm from tumor(s)); “Fa” = fatty liver tissue, “C” = cirrhotic tissue; “Fi” = fibrotic tissue; “PT” = tumor. *** = $p<0.001$; n.s. = Statistically no significant difference based on Mann-Whitney Rank Sum Test. Number of sampling points for each are the same as in Figures 5B-5D. Box plots show $75^{th}$ percentiles (with line marking the median), whiskers show the $90^{th}$ and $10^{th}$ percentiles, and circles show outliers.

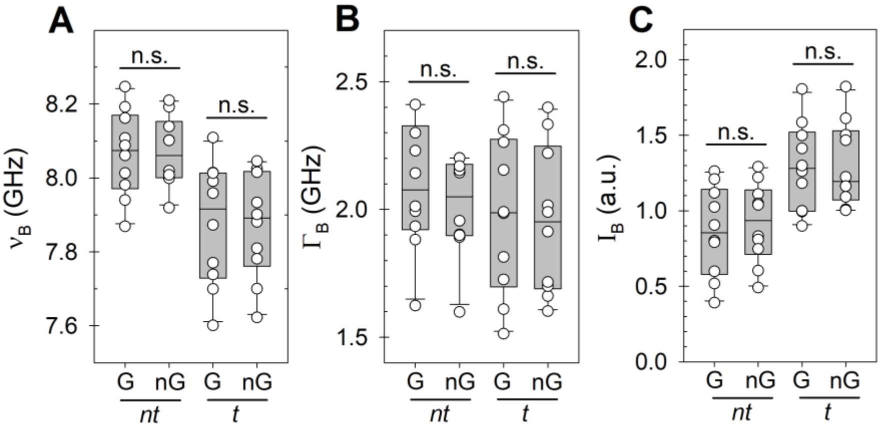


**Supplementary Figure 2: BLS parameters with and without *Gilsson’s capsule*.** $\nu_B$, $\Gamma_B$ and $I_B$ of non-tumor (*nt*) and liver tumor (*t*) regions with the Gilsson’s capsule intact (*G*) and then excised (*nG*), using the same BLS pencil-probe protocol as measurements in Figures 2-4 (and described in Online Methods). In all cases there are no statistically significant differences between when Gilsson’s capsule is left intact and when it is excised, suggesting that it does not significantly contribute to the BLS measured parameters. $n_{nt,G} = n_{nt,nG} = n_{t,G} = n_{t,nG} = 10$. n.s. = not significant.

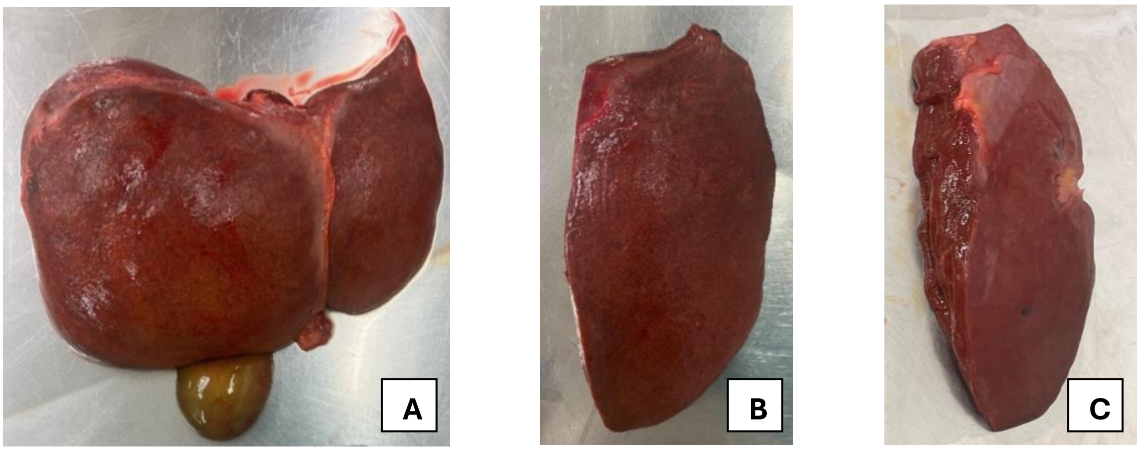


**Supplementary Figure 3: Photographs of resectioned livers. A.** Representative photograph of an excised liver with attached gallbladder. **B & C.** Examples of a resectioned Couinaud segment of a non-pathological liver (no tumors) (B), and a pathological liver with visible tumor (C).

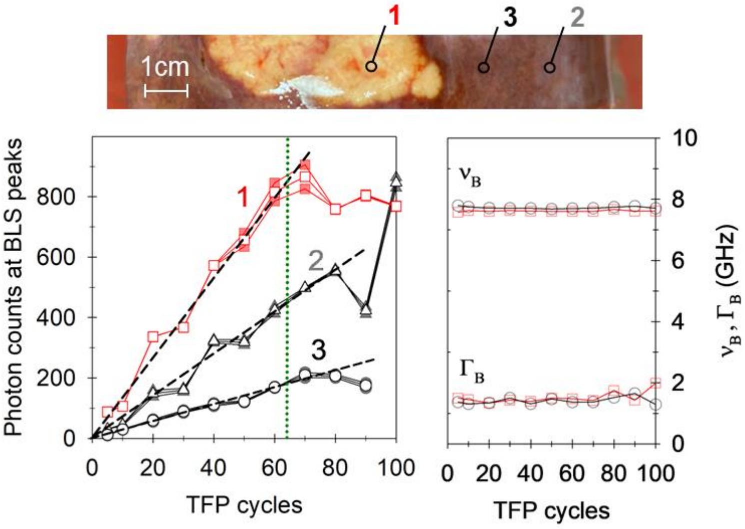


**Supplementary Figure 4: Scaling of BLS parameters with number of TFP cycles.** *Left:* Scaling of BLS peak photon counts for different numbers of TFP cycles (scans) in tumor (1) and away from tumors (2 & 3) at the positions shown in the photograph above (see Online Methods). Up to ~65 cycles we observe a linear increase. *Right:* Corresponding BLS frequency shift $\nu_B$ and linewidth $\Gamma_B$ showing no significant changes in either occurs below this number of cycles. This suggests that there are no significant tissue changes that affect the measured BLS parameters ($\nu_B$, $\Gamma_B$, $\mathrm{I}_B$) when performing <65 cycles.
